# Engineering a Generalist Biosensor for Medium-chain Oleochemicals

**DOI:** 10.64898/2026.12.07.771908

**Authors:** Pranay Talla, Nicole N. Zhao, Emily Stoler, Pamela A. Silver, Simon d’Oelsnitz

## Abstract

Medium-chain oleochemicals compose a multibillion-dollar industry of lubricants, fuels, and cosmetics among others, but their sustainable biosynthesis is limited by poor chain-length selectivity and the slow chromatographic measurements needed to quantify products. Genetically-encoded biosensors could relieve this bottleneck, yet none have been reported for medium-chain fatty alcohols or diols. Here, we identify that the multidrug repressor MtrR from *Neisseria gonorrhoeae* is responsive to medium-chain fatty acids in *Escherichia coli*. Using machine learning-guided design, we engineer a variant (MtrR-FAT) with a dynamic range over 40-fold and a limit of detection of ∼10 µM for nonanoic acid. A systematic analysis of chemical selectivity reveals that MtrR-FAT is broadly responsive to C7–C12 fatty alcohols, C8–C11 diols, and C8–C12 fatty acids, as well as the acyclic monoterpene alcohols geraniol, citronellol, and nerol. MtrR represents a versatile scaffold for genetically-encoded measurement of diverse medium-chain oleochemicals.

## Introduction

Medium-chain oleochemicals (MCOs) are a family of 6-12 carbon linear alkyl compounds that constitute a multi billion industry of lubricants, fuels, solvents, cosmetics, and food additives, among others^1^. MCOs are currently manufactured either by splitting coconut and palm kernel oil, or by oligomerizing petroleum-derived ethylene via the Ziegler process. Due to the low natural abundance of certain MCOs and the environmental impact of petroleum-sourced feedstocks, there has been increased interest in developing sustainable biosynthetic processes for MCO production^2^. Several innovations have been reported using two dominant biosynthetic pathways, fatty acid synthesis and reverse beta oxidation, which produce acyl-thioester intermediates that can then be converted into diverse MCOs via enzymes such as thioesterases, carboxylic acid reductases, and aldehyde reductases^2^.

A common challenge with implementing any of these strategies for MCO biomanufacturing is poor selectivity, leading to a wide distribution of compound chain lengths^3^. Several approaches have been used to improve chain length selectivity, such as enzyme engineering and tuning the ratios of pathway enzymes^4–7^. However, evaluating these methods is limited by slow measurement of product distribution using gas chromatography/mass spectrometry (GC/MS), which can take 10-60 minutes to analyze each sample^8^.

One recognized solution to the screening bottleneck is the use of genetically-encoded biosensors, which convert small molecule signals into rapidly measured gene expression outputs, such as fluorescence via GFP expression. In the past 15 years, several genetic sensors have been developed for oleochemical measurement. The transcription factor FadR from *Escherichia coli* was used to screen for improved acyl-CoA titers^9^. AlkS from *Pseudomonas putida* and its engineered derivatives have been used to measure C5-C10 alkanes and short-chain alcohols^10^. BmoR from *Thauera butanivorans* and its derivatives respond to C4–C6 linear and C3–C5 branched fatty alcohols^11^. The GPCR-based OR1G1 and Zn2Cys6-based War1p transcription factors have been used to measure decanoic acid and octanoic acid in yeast, respectively^12,13^. Finally, a lipoic acid auxotroph strain was used to screen for octanoic acid production in *E. coli*^14^.

Despite this progress, there exist no characterized biosensors for many desirable MCOs, including medium-chain fatty alcohols and diols. The PocR transcription factor from *Klebsiella pneumoniae* was recently engineered to respond to 1,4-butanediol, but not higher chain lengths^15^. Additionally, while the OR1G1 and War1p sensors respond to medium-chain fatty acids, their dynamic range is limited and they cannot be used within prokaryotic organisms often used for biomanufacturing. A significant gap in measurable MCO chemical space remains.

Here, we identify a biosensor responsive to C8-C12 fatty acids based on the prokaryotic transcription factor MtrR from *Neisseria gonorrhoeae*. Using machine learning-guided design, we engineer a variant termed MtrR-FAT with improved response to nonanoic acid, achieving a dynamic range over 40-fold and a limit of detection of ∼10 uM. A deep analysis of chemical selectivity reveals that MtrR-FAT is also highly responsive and broadly selective for C7-C12 fatty alcohols, C8-C11 fatty diols, and somewhat responsive to C11-C12 ω-hydroxy acids. Beyond MCOs, MtrR-FAT was also shown to respond to the acyclic monoterpene alcohols geraniol, citronellol, and nerol. MtrR represents a versatile biosensor scaffold for genetically-encoded measurement of diverse MCOs.

## Results

### Identification of a medium-chain fatty acid biosensor

We initially focused on identifying a prokaryotic transcription factor responsive to medium-chain fatty acids, which are representative of the oleochemical class. While no existing bacterial sensor has been reported to bind to these compounds, we hypothesized that members of a class of highly promiscuous transcription factors, called multidrug repressors, might elicit a response^16,17^. Therefore, we screened the chemical response of seven multidrug regulators sourced from the literature by designing genetic circuits whereby each regulator controls the expression of GFP (**Figure 1A**). Upon addition of C4-C9 fatty acids, the regulator MtrR from *Neisseria gonorrhoeae* was found to be responsive to heptanoate, octanoate, and nonanoate, as indicated by an increase in fluorescence (**Figure 1B**). Further characterization of chain length specificity revealed a preference for longer chain length acids (**Figure 1C**).

**Figure 1:**
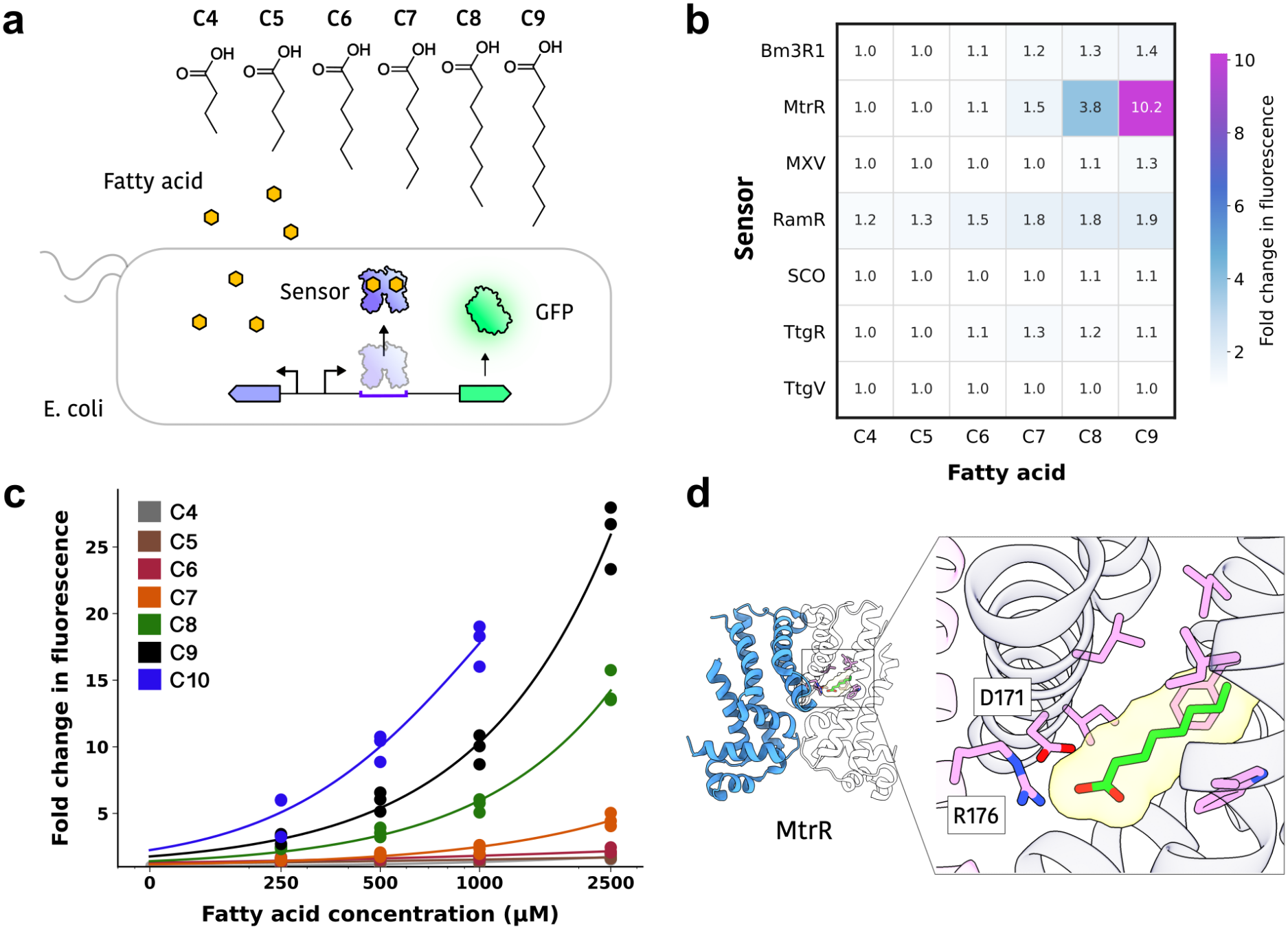
Identification of a medium-chain fatty acid biosensor. (a) Chemical structures of tested fatty acids (top) and schematic of the biosensor circuit linking sensor response to fluorescence via GFP expression (bottom). (b) Response of seven multidrug repressors to 1 mM of C4-C9 fatty acids, representing averages across three biological replicates. (c) Dose response of MtrR to C4-C10 fatty acids. Measurements were performed in biological triplicate and each point represents an individual measurement. Decanoate crashed out of solution at 2500 µM and was not plotted. (d) Global (left) and local (right) structure of MtrR (PDB: 6OF0) docked with nonanoic acid (green). Highlighted MtrR binding pocket residues are shown in pink. SCO: SCO4008; MXV: MXV43606.1.

To assess potential mechanisms for binding, we docked the solved X-ray structure of MtrR with nonanoic acid, which suggested that D171 may anchor the acid group while the long hydrophobic binding pocket tunnel fits to the ligand’s long alkyl chain^18^ (**Figure 1D**). This binding mode mimics that of the structures of MtrR solved in complex with testosterone, beta-estradiol, ethinyl estradiol, and progesterone, where D171 plays a central role in hydrogen bonding with the ketone or hydroxyl groups of these steroids^18^. While MtrR response to fatty acids was modest, it provided a scaffold for further improvement.

### Protein engineering improves MtrR response to nonanoic acid

We next aimed to engineer MtrR for improved response to fatty acids. We focused on nonanoic acid as our chemical target, since it falls directly in the middle of the medium-chain range (C6-C12). For this engineering campaign, the reporter gene was switched from GFP to RFP to lower background and improve dynamic range. Initial attempts focused on testing the response of rationally designed binding pocket mutations based on previously solved crystal structures. However, none of the designs improved response to nonanoic acid (**Supplementary Figure 1**).

To guide a more systematic design strategy, we used a consensus machine learning approach by combining the predicted fitness scores from the protein language model ESM2 and the evolutionary model EVmutation2, via the recently reported evedesign framework^19–21^ (**Figure 2A**). Substitutions with the highest predicted fitness scores from both models did not improve response, likely due to the complexity of the engineering task that requires the preservation of a delicate state-switching allosteric behaviour (**Supplementary Figure 2, 3**). As an alternative approach, we used the models to guide which residues to target for site-saturation mutagenesis, instead of which exact substitutions to make. We screened single and double residue saturation libraries at positions guided by the two models, which led to the identification of the single mutation V143F and double mutation Q63R & R64V that substantially improved response to nonanoic acid (**Figure 2B**). Combining the V143F, Q63R, and R64V mutations together further improved both the dynamic range and sensitivity to nonanoic acid (**Figure 2C**). Due to its improved response to a fatty acid, we termed this variant MtrR-FAT.

**Figure 2:**
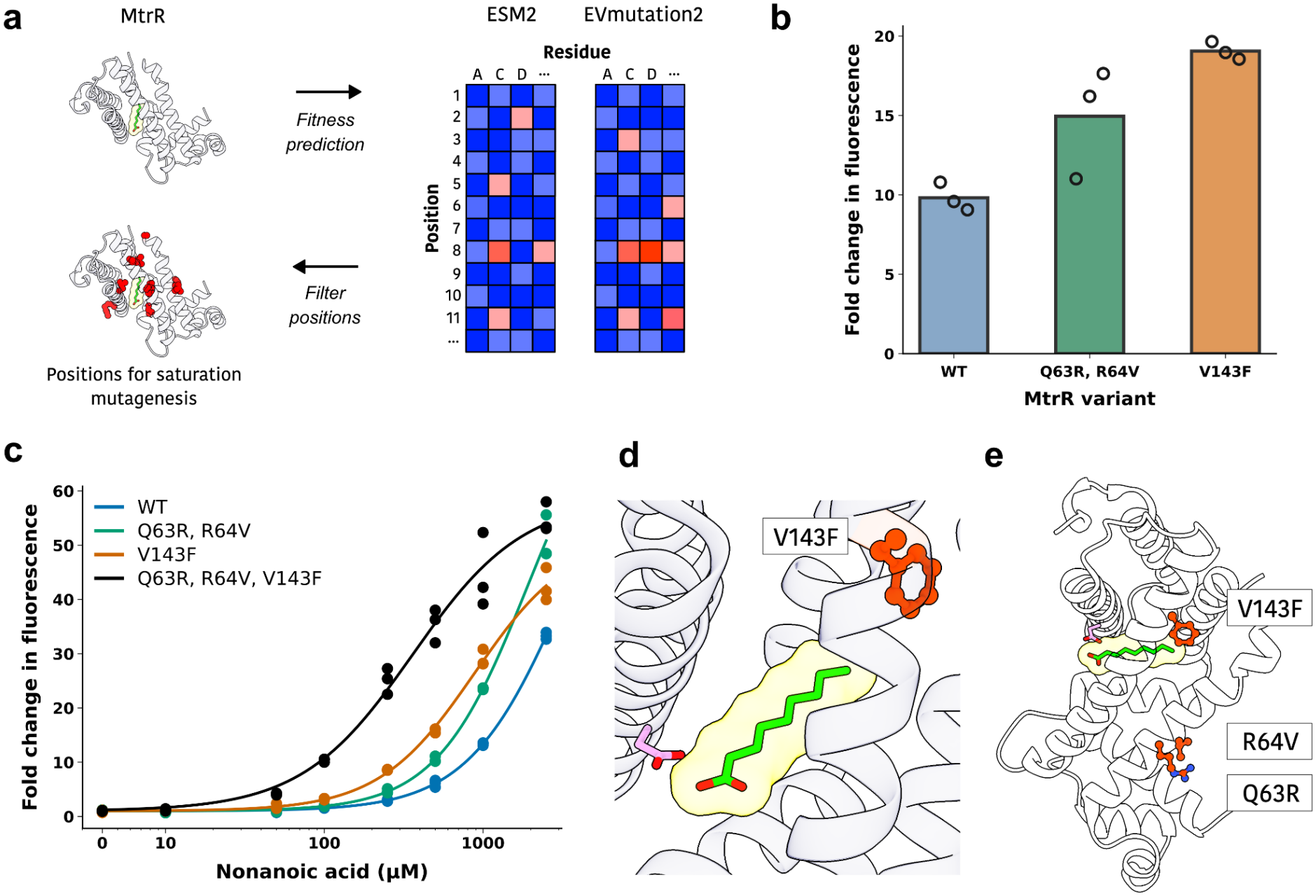
Engineering MtrR for improved response to nonanoic acid. (a) Machine learning-guided biosensor engineering workflow. The MtrR protein served as an input to predict fitness values for every single substitution using the ESM2 and EVmutation2 models, which flagged positions to target for saturation mutagenesis. (b) Response of WT MtrR and two variants identified from library screening to 1 mM of nonanoic acid. (c) Dose response of WT MtrR, the mutants, and a variant with all combined mutations (MtrR-FAT), to nonanoic acid. For (b) and (c), measurements were performed in biological triplicate and each point represents an individual measurement. Binding pocket (d) and global (e) predicted structure of the MtrR-FAT mutant docked with nonanoic acid. Mutant residues are labeled and shown in red ball-and-stick format.

Structural modeling of the MtrR-FAT variant docked with nonanoic acid provided plausible mechanisms for the improved responses. As residue 143 is at the opening to the ligand binding pocket, substituting valine for phenylalanine effectively shrinks both the pocket size and the pocket opening while maintaining hydrophobic interactions with the alkyl chain of the fatty acids (**Figure 2D**). Structural interpretations of the Q63R and R64V mutations are more complex. The R64V substitution may disrupt hydrogen bonds with D68, while the Q63R substitution may enable new interactions with H132, possibly shifting the backbone to more favorably interact with the fatty acid (**Figure 2E**).

To assess the effect of the mutations on specificity, we tested the response of MtrR and MtrR-FAT to the previously characterized inducer molecules beta-estradiol and progesterone. Compared to MtrR, MtrR-FAT had a slightly reduced response to beta-estradiol and a greatly reduced response to the larger progesterone molecule, indicating that the mutations are not only increasing fatty acid sensitivity, but they also adjust selectivity away from larger effector molecules (**Supplementary Figure 4**).

### MtrR-FAT is broadly responsive to medium-chain oleochemicals

Given the broad substrate scope of multidrug regulators, we hypothesized that MtrR-FAT may bind to a wider range of medium-chain oleochemicals beyond fatty acids and therefore decided to further characterize its ligand scope. We focused on testing MtrR-FAT with the 10-carbon member of six medium-chain oleochemical classes bearing different degrees of oxidation: alkanes, alcohols, diols, acids, ω-hydroxyl acids, and diacids (**Figure 3A**). Screening revealed a strong response to 1 mM of 1-decanol, 1,10-decanediol, and decanoic acid (**Figure 3A**), as well as a minor response to C11-C12 ω-hydroxy acids (**Supplementary Figure 5**).

**Figure 3:**
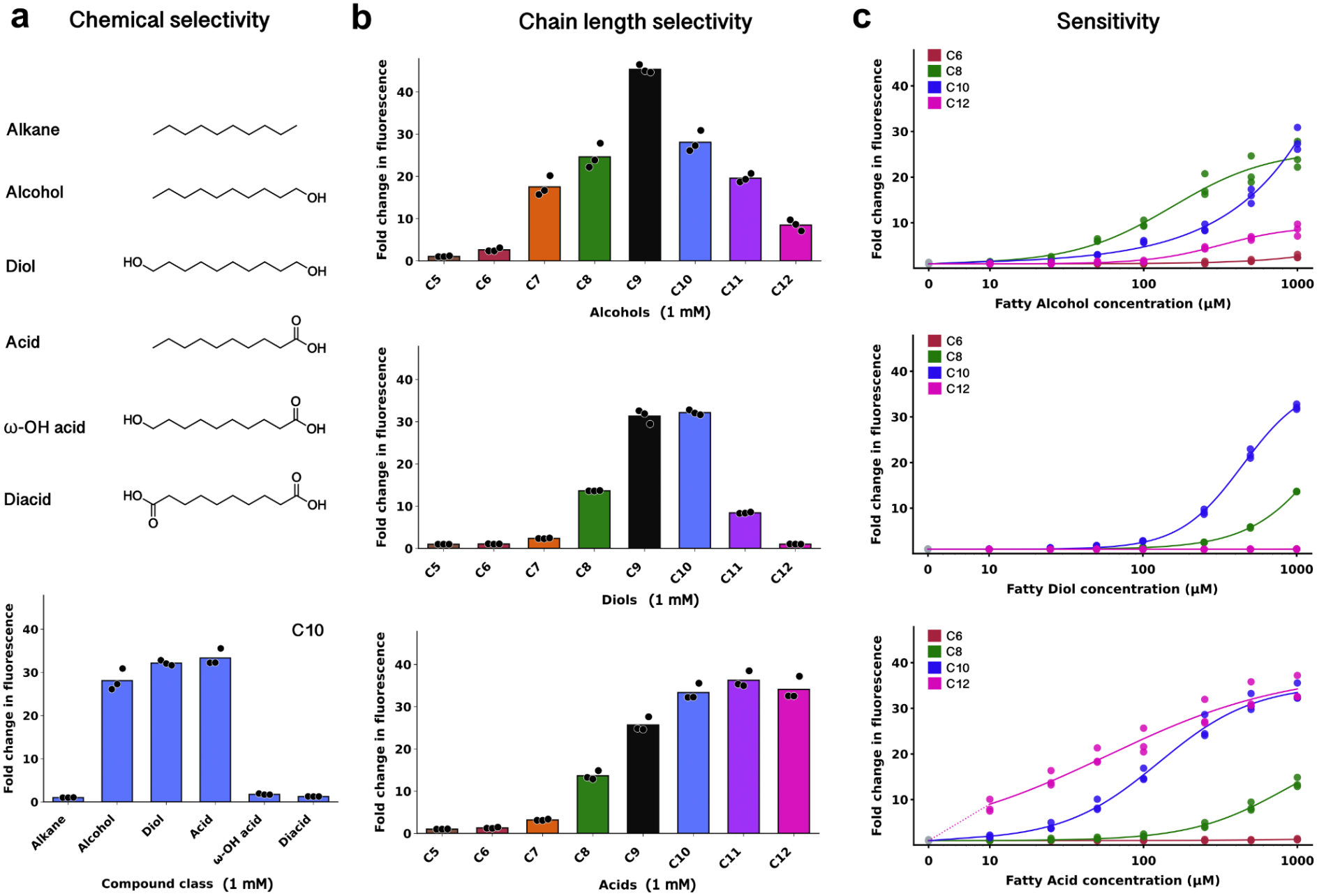
Characterizing MtrR-FAT response to medium-chain oleochemicals. (a) Structures of 10-carbon members of six different classes of medium-chain oleochemicals tested (top), as well as the response of MtrR-FAT to 1 mM of each compound (bottom). (b) Response of MtrR-FAT to 1 mM of five to 12-carbon members of fatty alcohols (top), diols (middle), and acids (bottom). (c) Concentration-dependent dose responses of MtrR-FAT to 6-, 8-, 10-, and 12-carbon members of fatty alcohols (top), diols (middle), and acids (bottom). Bars and fitted lines represent the averages of three biological replicate measurements, which are plotted individually as dots.

Encouraged by these results, we next assessed the chain length selectivity of MtrR-FAT to fatty alcohols, diols, and acids with chain lengths ranging from C5 to C12. MtrR-FAT produced a strong response to the nearly complete range of medium-chain fatty alcohols (C7-C12), peaking at 1-nonanol, and also responded strongly to a slightly more narrow range of diols (C8-C11), peaking between 1,9-nonanediol and 1,10-decanediol. The sensor’s response to fatty acids also covered the nearly complete medium-chain length range (C8-C12), but plateaued at the higher range instead of dropping off (**Figure 3B**). Characterizing the sensitivity of MtrR-FAT to each of the chemical groups with dose response assays revealed a very high sensitivity to fatty acids, followed by fatty alcohols, and finally diols (**Figure 3C**).

While the engineered MtrR-FAT mutant was responsive to fatty alcohols, diols, and some ω-hydroxy fatty acids, it was uncertain if the three mutations improved or weakened the response to these compounds. Upon comparing the selectivity, wild-type MtrR was found to produce a slightly higher response to 11-hydroxyundecanoic acid than MtrR-FAT (**Supplementary Figure 5**). Furthermore, wild-type MtrR was found to be more responsive to diols and less responsive to fatty alcohols compared to MtrR-FAT (**Supplementary Figure 6**). Together, these results further support the hypothesis that at least one of the three mutations shrinks the binding pocket and excludes larger molecules with greater polarity.

### MtrR-FAT is responsive to acyclic monoterpene alcohols

Encouraged by the wide response of MtrR-FAT to medium-chain fatty alcohols, diols, and acids, we assessed whether the protein would respond to a wider range of chemical analogs, including long-chain fatty acids (oleic acid and palmitic acid), sulfates (n-nonyl sulfate), esters (ethyl nonanoate and methyl nonanoate), ketones (2-decanone), and terpenes (geranylgeraniol, citronellol, geraniol, and nerol). MtrR-FAT responded strongly (20-45-fold) to acyclic monoterpene alcohols, which structurally resemble medium-chain fatty alcohols (**Figure 4, Supplementary Figure 7**). Interestingly, the response was noticeably different between geraniol and nerol despite their identical molecular mass, supporting the potential for terpene isomer discrimination using biosensors. A slight response was observed for the ketone (4-fold) and methyl ester (1.7-fold) analogs of nonanoic acid, indicating that terminal acid and alcohol groups are strongly favored (**Figure 4**). Finally, a minor response (∼1.5-fold) was produced by the long chain fatty acids oleic acid and palmitic acid, and no response was observed for geranylgeraniol or n-nonyl sulfate, which may be due to either low binding pocket affinity or the poor ability of these compounds to traverse the cellular membrane (**Figure 4**).

**Figure 4:**
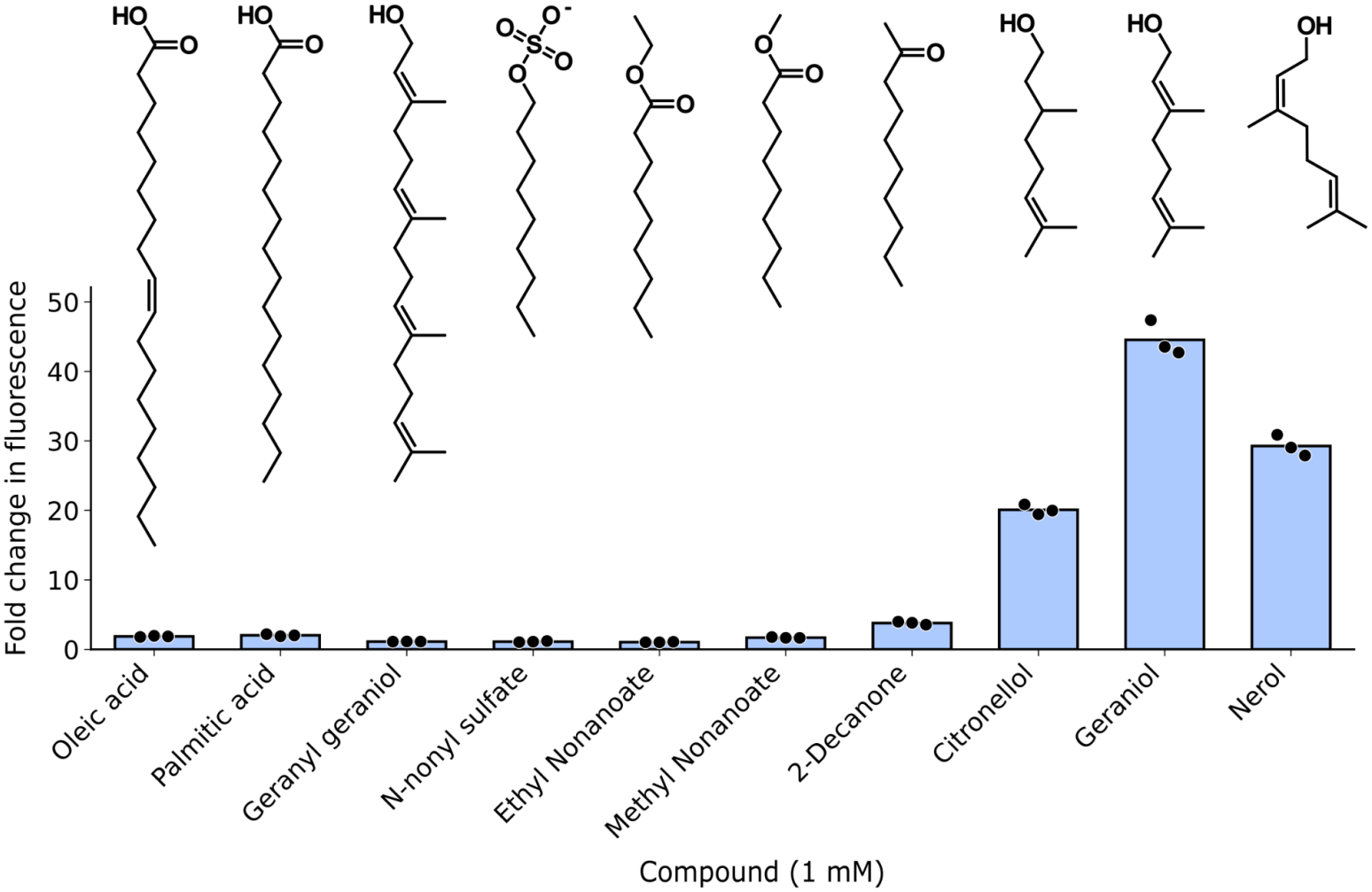
Response of MtrR-FAT to oleochemical analogs. Structures of compounds (top), and the corresponding response of MtrR-FAT (bottom). Bars represent the averages of three biological replicate measurements, which are plotted individually as dots.

## Discussion

Previously studied exclusively within the context of antimicrobial resistance, we demonstrate that the MtrR regulator from *N. gonorrhoeae* is a versatile biosensor for medium-chain oleochemicals with potential for applications in metabolic engineering and synthetic biology. To our knowledge, MtrR represents the first reported genetic sensor for medium-chain diols and alcohols, the first prokaryotic sensor for medium-chain fatty acids, and one of three available sensors for acyclic monoterpene alcohols^22,23^. Through protein engineering, we greatly improved the response of MtrR to fatty acids, highlighting the potential of protein engineering to derivatize this scaffold. Even without further engineering, our sensors can already measure fatty alcohols, acids, and monoterpenes well within the ranges produced with published E. coli strains^24–27^. They may also help pioneer *de novo* medium-chain diol biosynthesis, or enable dynamic regulation of efflux pumps to mitigate chemical toxicity^28,29^.

One limitation of the reported sensors for certain applications is their wide chemical selectivity. A core challenge in MCO biomanufacturing is achieving high purity for specific chain lengths, and while our MtrR sensors respond within the C6-C12 range, they poorly distinguish compounds that differ by single carbon atoms. Furthermore, fatty alcohols and diols are often biosynthesized from fatty acids, which MtrR sensors are more sensitive to. Therefore, further engineering is likely required to produce alcohol or diol-specific biosensors practical for strain engineering.

Additionally, our *in vivo* reporter assays do not account for confounding variables such as lipid membrane permeability and activity of endogenous *E. coli* enzymes. While fatty alcohols and diols are likely minimally transformed, fatty acids can be converted into thioester acyl-CoA derivatives via Aas, FadD, and FadK^30–32^. Regarding permeability, neutral fatty alcohols and diols are thought to passively diffuse across the membrane, but fatty acids with a negative charge at physiological pH poorly diffuse and rely more on transport proteins such as FadL^33,34^. Other measurement complications include active extrusion by efflux pumps, cellular toxicity at higher compound concentrations, and poor aqueous solubility of alkanes. Future *in vitro* characterization of MtrR binding affinities could resolve these effects.

Broadly, MtrR represents a privileged scaffold for sensing diverse C6-C12 alkyl compounds with applications beyond biomanufacturing. We found that MtrR produced a minor ∼2-fold response to perfluorononanoic acid *in vivo*, thus further engineering may provide a much needed diagnostic for surveillance of persistent environmental pollutants^35^ (**Supplementary Figure 8**). Additionally, recent developments in real-time monitoring of human gut metabolites may synergize with MtrR sensors, as medium-chain fatty acids have been correlated with inflammatory bowel disease^36,37^. In summary, MtrR-based sensors now enable cellular recognition of high value medium-chain oleochemicals, unlocking novel applications in synthetic biology.

## Methods

### Strains, Plasmids, and Media

*E. coli* DH10B (New England Biolabs, Catalog #: C3019H) was used for all routine cloning and biosensor characterization. LB Miller (LB) medium (BD Biosciences: 244620) was used for routine cloning, and fluorescence assays. LB with 1.5% agar (BD Biosciences: 244520) plates were used for routine cloning. LB supplemented with 50 μg/mL kanamycin was used for culturing strains containing biosensor plasmids. The plasmids described in this work were constructed by Twist Bioscience. For transformation, chemically competent cells were thawed on ice, then 20 μL of cells were mixed and incubated on ice with 1 μL of plasmid for five minutes. Then, cells were heat shocked at 42 °C for 45 seconds, put back on ice for 2 minutes, and then 100 μL of SOC media was added. The resulting culture was shaken at 37 °C and 250 r.p.m. for 1 hour, and 20 μL of this culture was then plated on an agar plate with kanamycin. The following day, colonies were picked into liquid LB media and grown overnight at 37 °C and shaken at 250 r.p.m.. The next day, glycerol stocks were made by mixing 500 uL of cell cultures with 500 uL of 40% glycerol, which were stored in -80 °C freezer.

### Chemicals

All chemicals were prepared as 100 mM stocks in DMSO, with the exception of decane (prepared as a 100 mM stock in ethanol), and the steroids beta-estradiol and progesterone (prepared as 10 mM stocks in DMSO). 10X working stocks for induction were prepared by diluting the 100 mM chemical stocks into LB media to reach the desired concentration. Ambeed was the vendor for the purchase of Geranylgeraniol (A682516), Geraniol (A107131), Nerol (A643146), Citronellol (A117463), Methyl nonanoate (A215641), Ethyl nonanoate (A149395), 2-Decanone (A237354), 1-Dodecanol (A796596), 1-Undecanol (A807663), 1-Decanol (A710792), 6-Hydroxyhexanoic acid (A247480), 7-Hydroxyheptanoic acid (A105129), 8-hydroxyoctanoic acid (A200175), 8-Carboxyoctanol (A157334), 10-Hydroxydecanoic acid (A114969), 11-Hydroxyundecanoic acid (A663170), 12-Hydroxydodecanoic acid (A111111), 1,6-Hexanediol (A310995), 1,7-Heptanediol (A415270), 1,8-Octanediol (A114199), 1,9-Nonanediol (A822535), 1,10-Decanediol (A767208), 1,11-Undecanediol (A417809), 1,12-Dodecanediol (A1495981), Undecanoic Acid (A320799), Lauric Acid (A244321), Decanedioic acid (A109865), Azelaic acid (A121847), Suberic Acid (A384765). Other chemicals were sourced from the following vendors: Valeric acid (Sigma Aldrich: 240370-5ML), Hexanoic acid (Sigma Aldrich: 153745-2.5G), Heptanoic acid (Sigma Aldrich: 43858-1ML), Octanoic acid (Sigma Aldrich: C2875-10ML), Nonanoic acid (Sigma Aldrich: N5502-25G), Decanoic acid (Millipore Sigma: C1875-100G), beta-Estradiol (Sigma Aldrich: E1024-1G), Progesterone (MedchemExpress: HY-N0437), Sodium n-nonyl sulfate (Fischer Scientific: AAL0641806).

### Biosensor Response Assay

The following protocol was used to generate data shown in Figures 1b, 1c, 2b, 2c, 3, and 4. Each biosensor plasmid was transformed into chemically competent DH10B *E. coli* cells (New England Biolabs, Catalog #: C3019H) and plated on an LB agar plate containing kanamycin. The next day, three colonies were picked from each transformation plate and were grown overnight in 5 mL of LB media with kanamycin, shaken at 250 rpm in an INFORS Multitron Standard shaking incubator. The following day, 20 μL of each culture was used to inoculate separate wells in a 2 mL 96-deep-well plate (Corning, P-DW-20-C-S) containing 900 μL of LB media and sealed with an AeraSeal film (Excel Scientific). After 2.5 hours of growth at 37 °C shaking at 900 r.p.m., cultures were induced with 100 μL of LB media containing the target compound dissolved in DMSO (for all compounds except decane, which was dissolved in ethanol). Cultures were grown for an additional 4 hours at 37 °C and 900 r.p.m. and subsequently centrifuged (3500g, 4 °C, 10 minutes). The supernatant was removed, and cell pellets were resuspended in 1 mL PBS (137 mM NaCl, 2.7 mM KCl, 10 mM Na_2_HPO_4_, 1.8 mM KH_2_PO_4_, pH 7.4). One hundred microliters of the cell resuspension for each condition was transferred to a 96-well microtiter plate (Corning, 3904), from which the fluorescence (RFP: excitation, 569 nm; emission, 600 nm, GFP: excitation, 475 nm; emission, 509 nm) and absorbance (600 nm) were measured using a plate reader (Biotek Neo2SM).

### Protein engineering

Initial protein engineering attempts focused on targeted structure-guided substitutions. Mutations were made by PCR using primers encoding desired mutations and circularized using Gibson assembly. Subsequently, the evedesign tool (evedesign.bio) was used to guide mutagenesis. The MtrR protein (WP_003693763.1) was used as the input, and both the ESM2 and EVmutation2 models were used to generate fitness predictions for all possible substitutions. This analysis guided the design of site-saturation libraries targeting one or two positions for saturation mutagenesis. To generate these libraries, primers encoding the degenerate NNS nucleotides at specified positions were used to amplify the MtrR gene, which was cloned using Gibson assembly, transformed into E. coli, and plated on an LB agar plate. Subsequently, 44 colonies were picked into liquid LB media in a 2 mL deep well plate and grown overnight. The following day, 20 uL of the cultures were transferred to a new 2 mL deep well plate in duplicate, and grown for 2.5 hours at 37 °C shaking at 900 r.p.m.. Then, one of the duplicate cultures was induced with nonanoic acid to a final concentration of 1 mM, the cultures were grown for an additional 4 hours, and subsequently centrifuged (3500g, 4 °C, 10 min). The supernatant was removed, cell pellets were resuspended in 1 mL PBS (137 mM NaCl, 2.7 mM KCl, 10 mM Na_2_HPO_4_, 1.8 mM KH_2_PO_4_, pH 7.4), and 100 microliters of the cell resuspension for each condition was transferred to a 96-well microtiter plate (Corning, 3904), from which the RFP fluorescence (excitation, 569 nm; emission, 600 nm) and absorbance (600 nm) were measured using a plate reader (Biotek Neo2SM). Plasmids from strains that displayed a high fold change in fluorescence with vs without nonanoic acid were sequenced using whole plasmid sequencing (Plasmidsaurus).

### Computational modeling, docking, and protein design

AlphaFold was used to generate a predicted structure of the MtrR-FAT protein^38^. The SwissDock software was used to dock the nonanoic acid structure into the binding pocket of wild-type MtrR (PDB: 6OF0) and MtrR-FAT^39^. The evedesign framework (https://evedesign.bio/) was used with default settings to generate fitness effect predictions using the ESM2 and EVmutation2 models^21^.

### Statistics and reproducibility

All data are displayed as averages overlaid with individual datapoints. Error bars represent the mean ± standard deviation where present. All experimental assays were performed in biological triplicate, which represent three individual bacterial colonies picked from a single agar plate derived from a single transformation. Bar graphs were all plotted in Python 3.10.6 using Matplotlib 3.8. Dose–response curves were plotted in Python 3.11.4 using Matplotlib 3.7.2. Dose–response curves and EC50 values were estimated using cmdstanpy, version 1.1.0 (with Python 3.11.4).

## Data Availability

Raw data for all figures as well as code used to generate all plots are available in the GitHub repository: https://github.com/simonsnitz/mc-oleosensors. NCBI accession identifiers for all regulators used in this study are provided as follows: MtrR (WP_003693763.1), RamR (WP_000113609.1), TtgR (AAK15050.1), Bm3R1 (WP_013083972.1), MXV (MXV43606.1), SCO (WP_011029378.1), and TtgV (WP_014003968.1). The biosensor plasmid for MtrR-FAT regulating RFP expression was deposited in Addgene (Catalog: 262216). All other relevant data are available from the corresponding authors upon request.

## Supporting Information

1. Response of wild-type and mutant versions of MtrR to various small molecules (PDF)

## Author Contributions

S.D. conceived of the study and designed all experiments. S.D, P.T., and N.N.Z. performed the experiments. S.D., wrote the manuscript with support from E.S. and P.A.S.. S.D. and P.A.S. supervised all aspects of the study.

## Acknowledgements

Funding from the Wyss Institute as well as the Synthetic Biology HIVE at Harvard Medical School is acknowledged. The authors would like to thank Dr. Noah Olsman and Dr. Raquel Ferrer-Espada for helpful discussions. The authors would also like to thank the evedesign team, including Thomas Hopf, Martin Steinegger, Deborah Marks, and Milot Mirdita.

