## Supplementary Figures 1-8 for "Engineering a Generalist Biosensor for Medium-chain Oleochemicals"

This PDF file includes:

Supplementary Figure 1 - 8

### Supplementary Figures

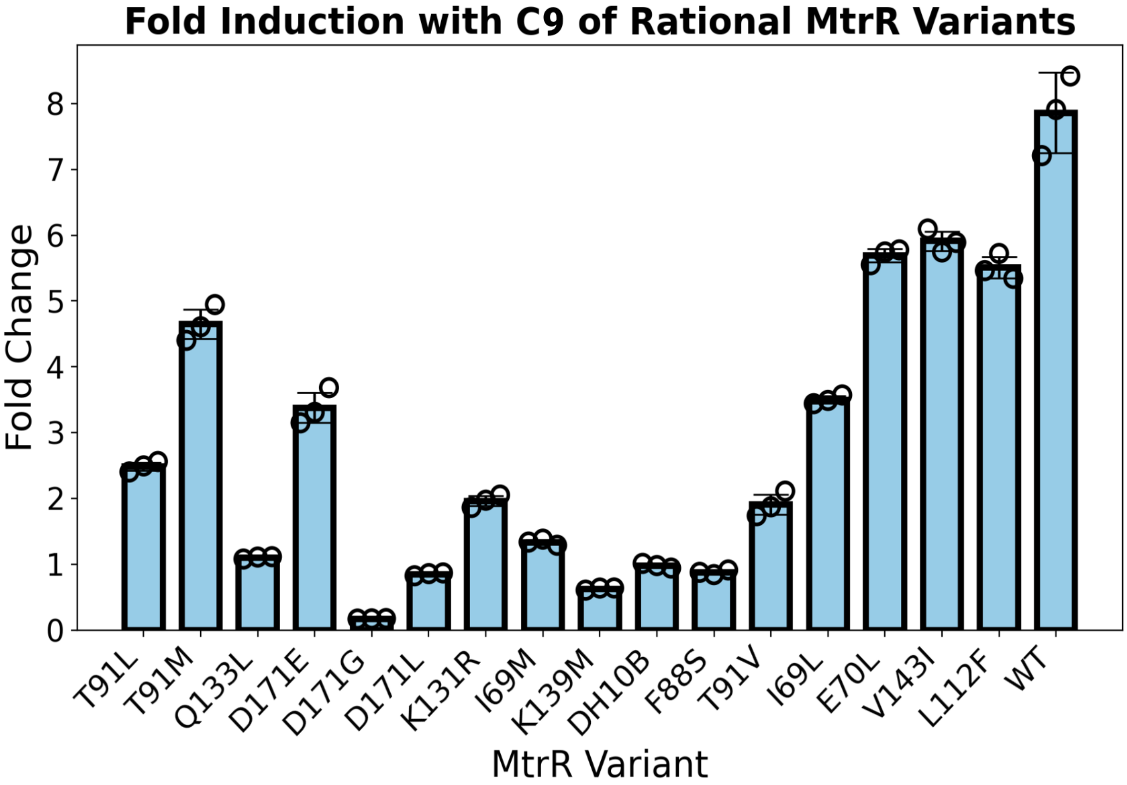


**Supplementary Figure 1. Response of rationally designed MtrR mutants to 1 mM of nonanoic acid.** Measurements were performed in biological triplicate. Unfilled circles represent individual data points. Error bars represent one standard deviation +/- the mean.

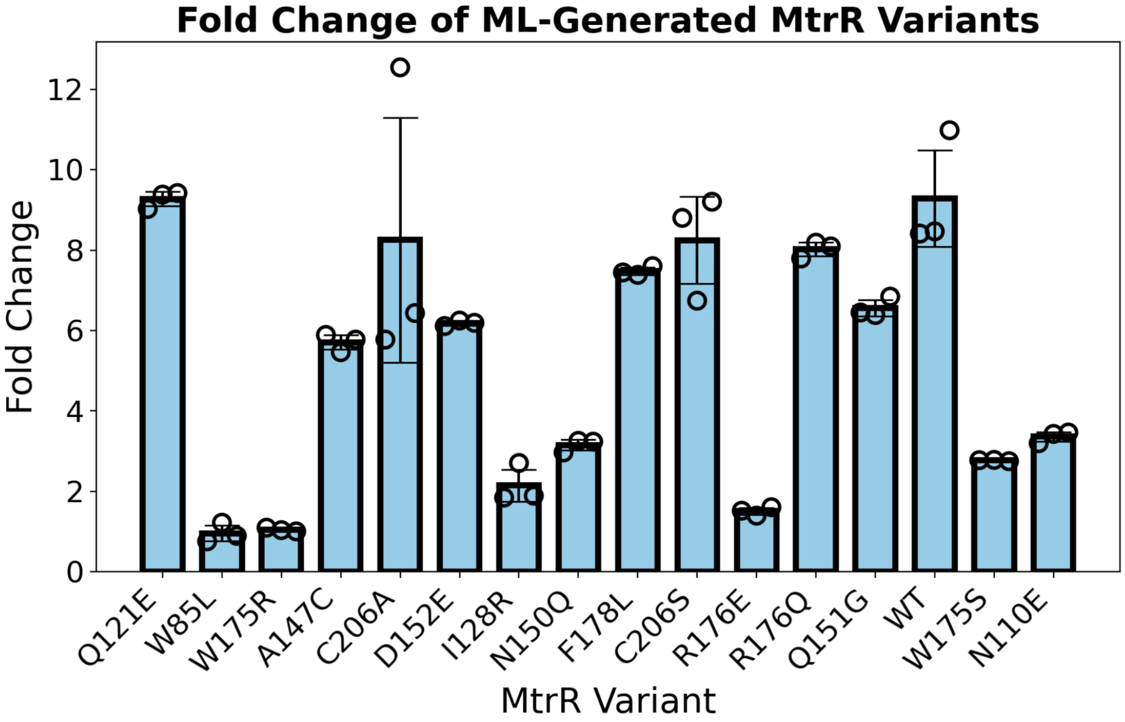


**Supplementary Figure 2. Response of machine learning-guided MtrR mutants to 1 mM of nonanoic acid.** Measurements were performed in biological triplicate. Unfilled circles represent individual data points. Error bars represent one standard deviation +/- the mean.

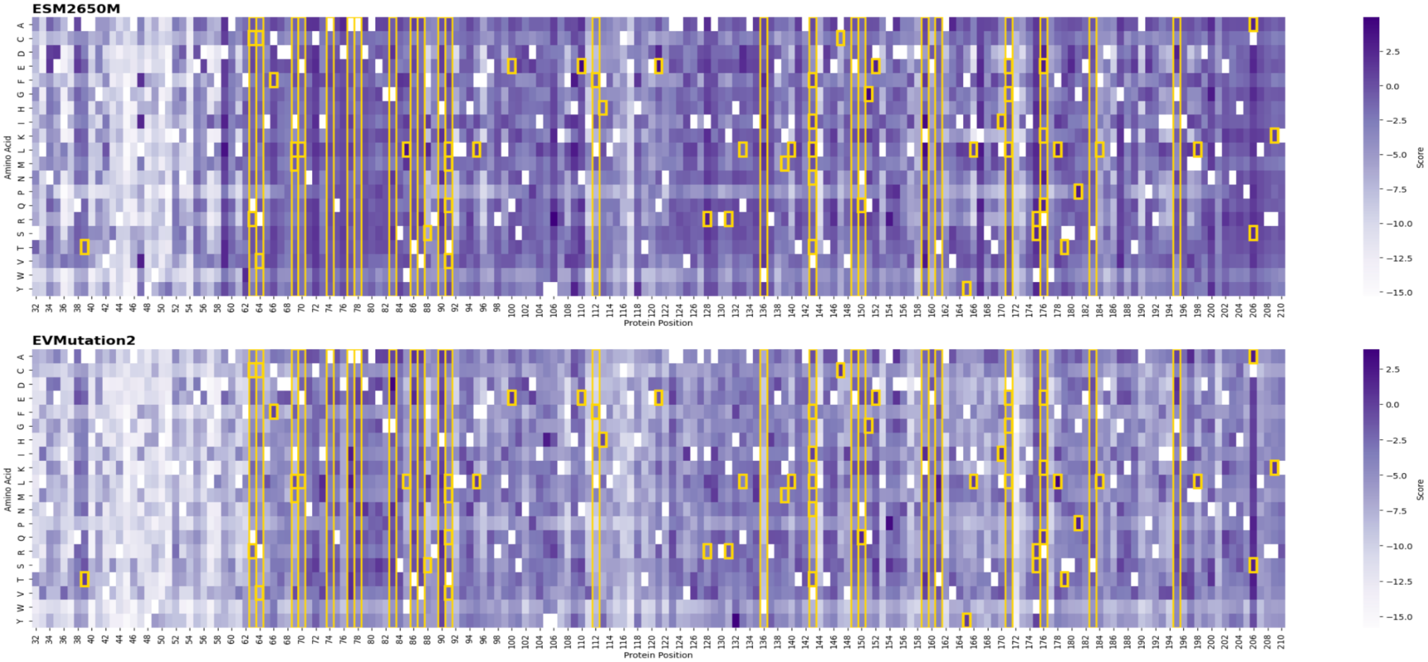


**Supplementary Figure 3. Fitness prediction scores for all substitutions in the MtrR protein**. Fitness predictions were made by the ESM2 (top) and EVmutation2 (bottom) models. Columns denote positions along the MtrR protein, excluding the DNA binding domain, and rows represent one of twenty amino acids. Columns outlined in yellow indicate residue positions flagged for saturation mutagenesis, and boxes outlined in yellow represent specific substitutions flagged by the models.

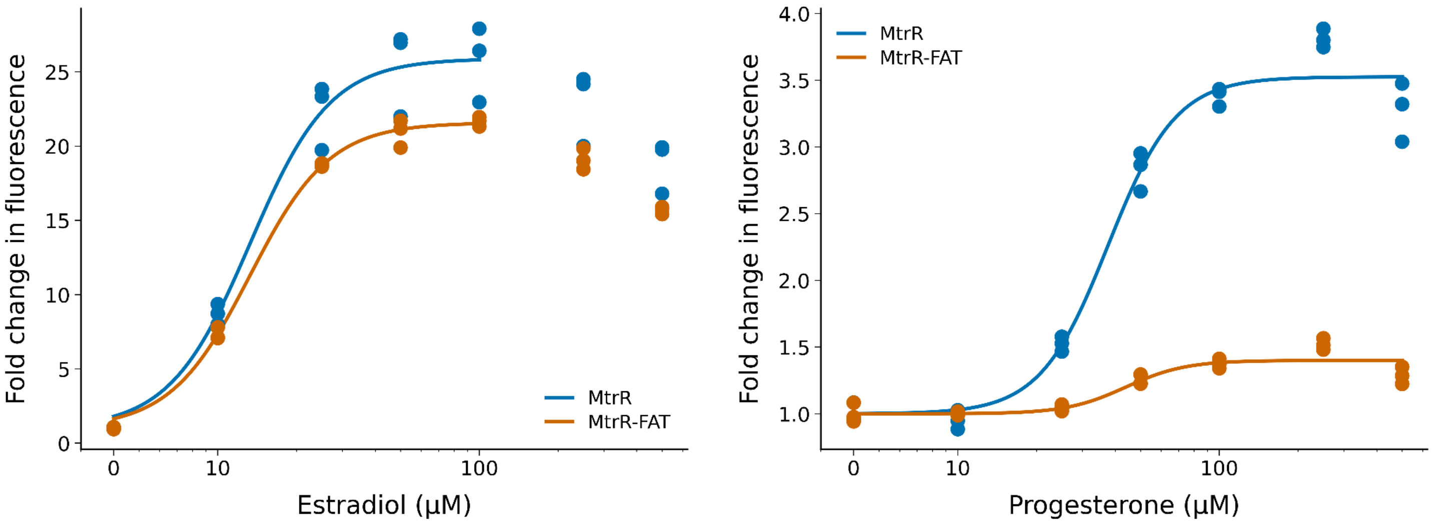


**Supplementary Figure 4. Response of MtrR and MtrR-FAT to steroids.** Measurements were performed in biological triplicate. Filled circles represent individual data points.

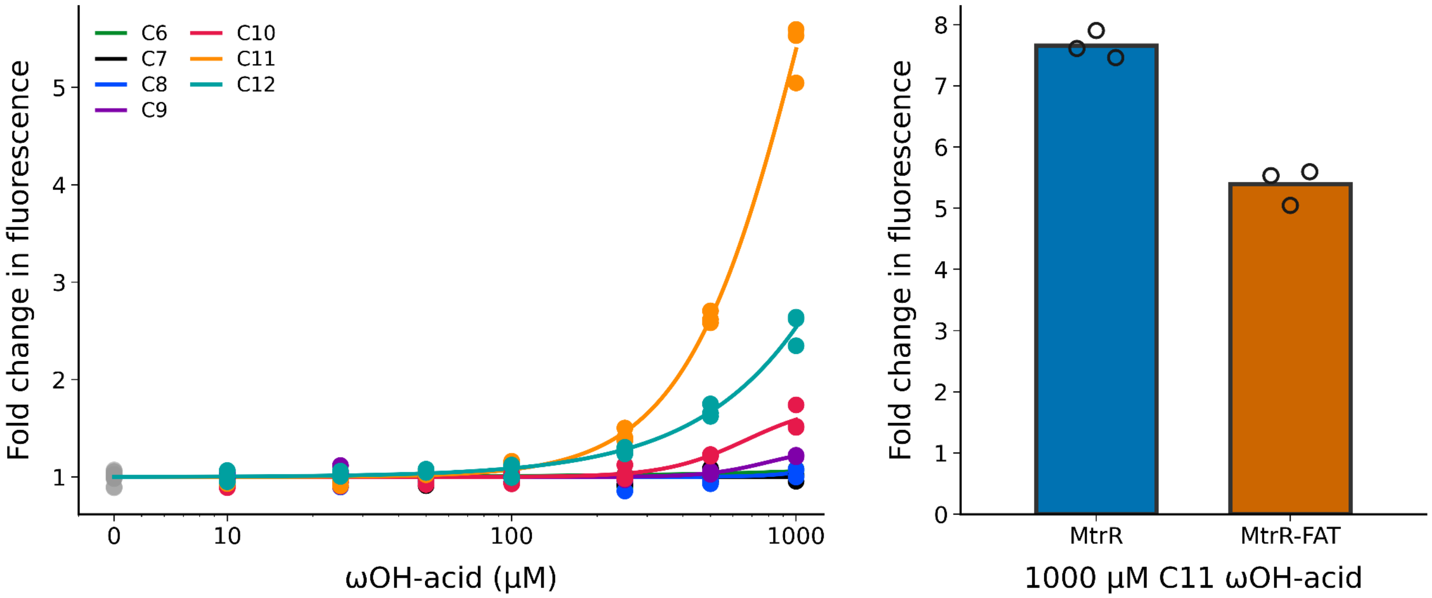


**Supplementary Figure 5. Response of MtrR and MtrR-FAT to omega-hydroxy fatty acids.** (left) Dose response of MtrR-FAT to C6-C12 omega-hydroxy fatty acids. Filled circles represent individual data points. (right) Response of MtrR (blue) and MtrR-FAT (orange) to 1 mM of 11-Hydroxyundecanoic acid. Unfilled circles represent individual data points. All measurements were performed in biological triplicate.

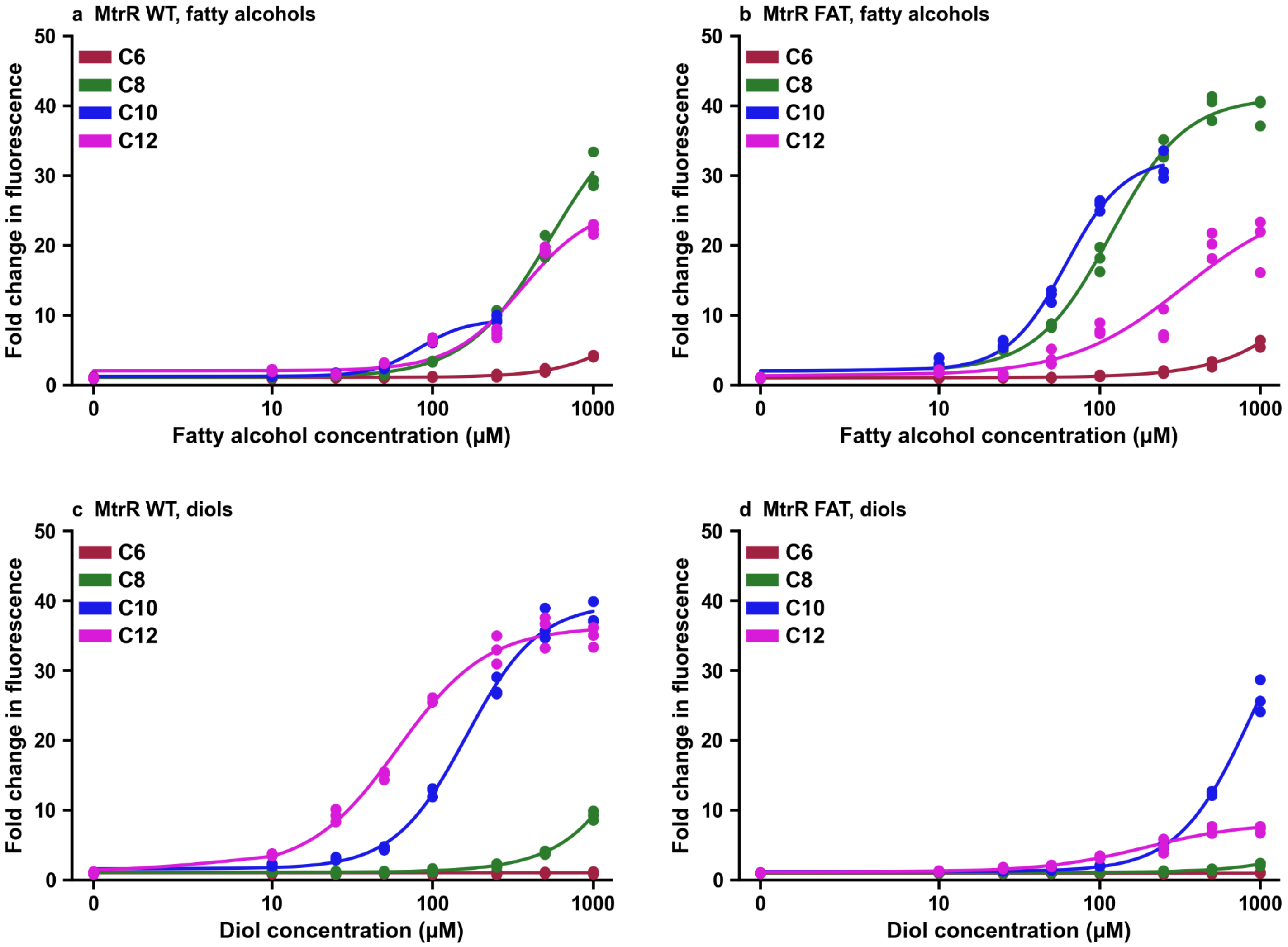


**Supplementary Figure 6. Dose responses of MtrR and MtrR-FAT to fatty alcohols and diols.** (a) Dose response of wild-type MtrR to C6, C8, C10, and C12 fatty alcohols. (b) Dose response of MtrR-FAT to C6, C8, C10, and C12 fatty alcohols. For both (a) and (b), the 500 µM and 1000 µM concentrations of C10 were omitted due to poor cell growth. (c) Dose response of wild-type MtrR to C6, C8, C10, and C12 diols. (d) Dose response of MtrR-FAT to C6, C8, C10, and C12 diols. All measurements were performed in biological triplicate. Filled circles represent individual data points.

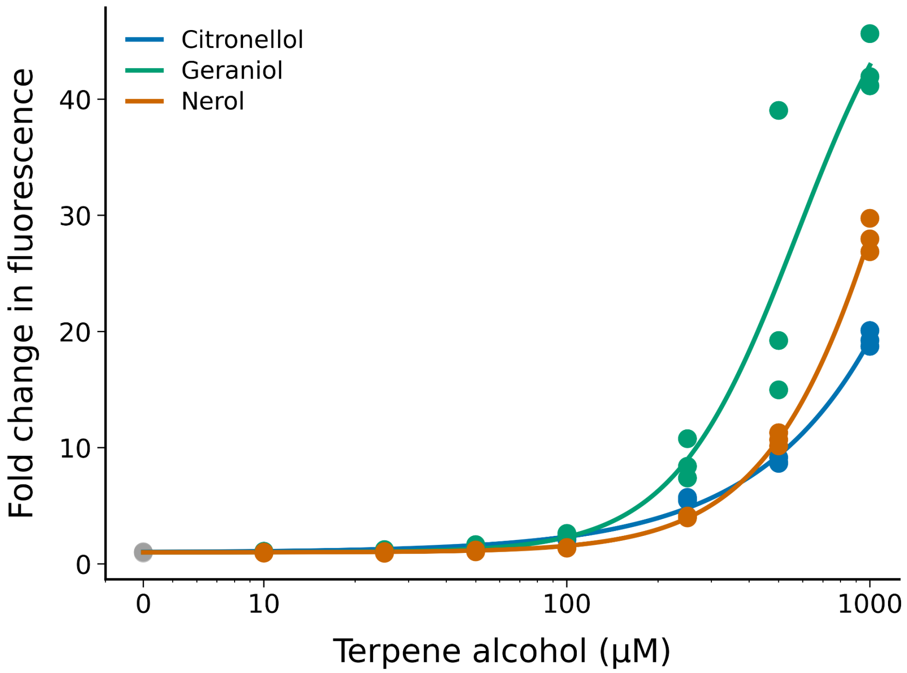


**Supplementary Figure 7. Dose responses of MtrR-FAT with acyclic monoterpene alcohols.** Measurements were performed in biological triplicate. Filled circles represent individual data points.

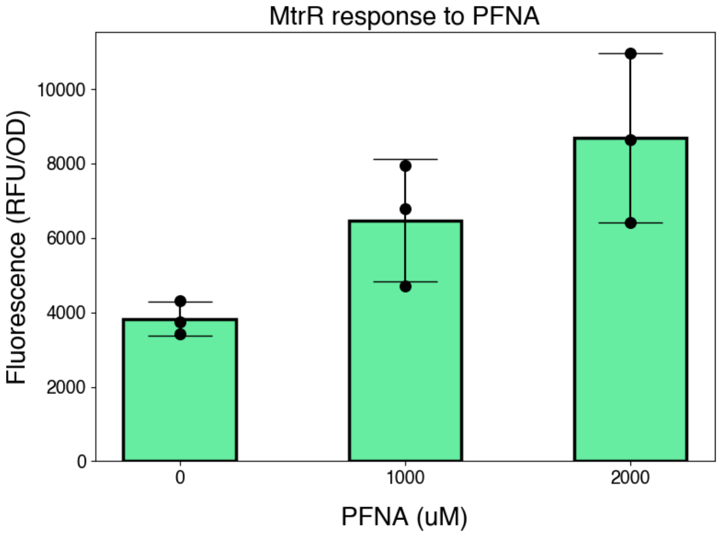


**Supplementary Figure 8. MtrR response to perfluorononaoic acid (PFNA)**. Measurements were performed in biological triplicate. Filled circles represent individual data points. Error bars represent one standard deviation +/- the mean.
